# The catechol structure of catecholamines rescues memory and synaptic function by reducing amyloid burden in an Alzheimer’s disease mouse model

**DOI:** 10.64898/2026.12.08.772097

**Authors:** Eduardo Hernández-Ortiz, Donovan K. Gálvez-Márquez, Lucia Landa-Navarro, Miguel Tapia-Rodríguez, Federico Bermúdez-Rattoni, Perla Moreno-Castilla

## Abstract

**Aims:** Recent advances in immunotherapy for Alzheimer’s disease (AD) have demonstrated the feasibility of reducing amyloid-beta (Aβ) deposits. Expanding strategies that integrate amyloid modulation with synaptic support may further enhance functional outcomes. Endogenous molecules capable of modulating Aβ aggregation represent a promising approach. Catecholamines, regulators of cognition and synaptic plasticity, contain a catechol moiety shown in vitro to interfere with Aβ aggregation and other misfolded proteins. Whether these effects translate into effective Aβ reduction and cognitive improvement in preclinical AD models remains unclear.

**Objective:** To evaluate the effects of systemic catechol treatment on Aβ burden and memory performance in the triple transgenic AD (3xTg-AD) old mouse model.

**Methods:** Experiments were conducted in 12–14-month-old 3xTg-AD mice and wild-type controls. 3xTg-AD mice received systemic catechol treatment for 20 days 3xTg-AD mice received systemic catechol treatment for 20 days. Hippocampal Aβ burden, spatial memory, synaptic plasticity in the Schaffer collateral–CA1 pathway, and basal hippocampal extracellular dopamine levels were assessed. In a complementary acute experiment, catechol or dopamine was infused directly into the hippocampus, and local Aβ burden was quantified 24 hours later.

**Results:** Systemic catechol treatment reduced hippocampal Aβ levels, improved spatial memory, restored synaptic plasticity in a dose-dependent manner, and increased basal hippocampal extracellular dopamine. Intrahippocampal catechol or dopamine reduced Aβ accumulation within 24 hours.

**Conclusions:** Catechol decreases amyloid pathology while enhancing catecholaminergic activity to support cognitive function, representing a therapeutic strategy linking amyloid reduction with functional recovery.

## Introduction

Current clinical treatments for Alzheimer’s disease (AD) primarily focus on reducing the amyloid beta (Aβ) burden through immunotherapies, such as monoclonal antibodies that target either insoluble Aβ in extracellular plaques ^1,2^ or soluble Aβ in oligomeric forms ^3^. While these therapies have been successful in lowering Aβ levels, improvements in cognitive function have been moderate, and they are associated with significant side effects, including cerebral edema and microhemorrhages. This underscores the need for additional therapeutic strategies that not only tackle Aβ pathology but also enhance synaptic function and neurotransmitter balance to achieve significant cognitive benefits.

One promising yet underexplored approach involves small molecules that can disrupt misfolded protein aggregates while also modulating cognition. Catechol is a striking example: as a simple aromatic dihydroxy compound, it not only interferes with pathogenic protein aggregation, but also serves as the core structural motif of critical neurotransmitters, such as dopamine and norepinephrine, that support memory and synaptic plasticity. Catechol-containing molecules have been shown to inhibit and disaggregate Aβ fibrils *in vitro* ^4–6^, as well as other misfolded proteins ^7–9^. Moreover, catechol and its derivatives promote Aβ disaggregation by directly interacting with specific residues in the Aβ peptide sequence, leading to disruption of fibril structure within 24 hours of incubation ^4^. Interestingly, catechol-containing neurotransmitters such as dopamine and norepinephrine have also been shown to interfere with Aβ aggregation *in vitro* ^10^.

Additionally, catecholamines are critical for regulating cognition, motivation, and synaptic plasticity. Reduced catecholaminergic release and changes in transporter and receptor expression correlate with AD progression ^11–18^. Axonal catecholaminergic denervation has also been linked to worsening cognitive symptoms in AD ^13,19,20^. Therefore, increasing catecholaminergic activity has been shown to offer a potential therapeutic value ^21^. For example, systemic administration of levodopa, a dopamine precursor containing a catechol ring, has been shown not only to improve spatial memory in transgenic AD mice, but also to promote Aβ degradation and reduce Aβ burden ^22^. Similarly, chronic subcutaneous administration of apomorphine, a dopamine receptor agonist containing a catechol moiety, enhances spatial memory retention and significantly reduces intracellular Aβ deposition in the dorsal hippocampus ^23^. In contrast, other dopaminergic agonists, such as pramipexole, which lacks a catechol moiety in its structure, fail to show a reduction in Aβ aggregation or improved cognition in AD models ^22^. These results suggest that the therapeutic effects of levodopa and apomorphine may arise not only from enhanced catecholaminergic activity but also from mechanisms driven by their catechol structure, which may promote Aβ clearance and degradation.

Importantly, recent human data strengthen this rationale. In a large retrospective study, exposure to levodopa/carbidopa, both catechol-containing compounds, was associated with lower cerebrospinal fluid levels of Aβ, phosphorylated tau, and total tau, as well as reduced progression from mild cognitive impairment (MCI) to dementia. Notably, these effects were not observed with other antiparkinsonian medications ^24^. Based on this converging evidence, we hypothesized that chronic administration of catechol, but not 1,3-benzodioxole, a non-hydroxylated structural analog, would reduce Aβ accumulation and improve cognitive performance in aged 3xTg-AD mice. This study was designed to test that hypothesis and to explore the dual impact of catechol on amyloid pathology and catecholaminergic function.

## Subjects, materials, and methods

### Animals

Male and female 3xTg-AD mice aged 12–14 months, as well as male and female wild-type (WT) controls, were housed individually with food and water available ad libitum under a standard 12-h light/dark cycle (lights on at 7:00 a.m.). The room temperature was controlled at 21-23 °C, and humidity was maintained at 40-60%. The study protocol FBR30-14 was approved according to the procedures for the Care and Use of Laboratory Animals of Instituto de Fisiología Celular, UNAM, and the National Norm for the Use of Animals (NOM-062-ZOO-1999).

### Systemic drug administration

Chronic treatment consisted of the administration of catechol, benzodioxole, or vehicle solutions. Body weight measurements were normalized three-day weight baseline obtained before treatment administration. Intraperitoneal catechol (5 or 10 mg/kg), benzodioxole (10 mg/kg, or vehicle solution (all from Sigma-Aldrich) were administered daily for 20 days, at the same time of day. The vehicle solution contained 5% DMSO (Sigma-Aldrich) and 0.9% NaCl. Solutions were freshly prepared at equimolar concentrations before each administration. Body weight and motor function were monitored throughout the treatment period.

### Euthanasia and histological procedure

Animals received a lethal dose of 50 mg/kg pentobarbital (PiSA®), diluted 1:1 with 0.9% saline, and were subsequently perfused intracardially with 10 mL of 0.9% isotonic saline, followed by 10 mL of 4% paraformaldehyde in phosphate buffer (PB; 0.2 M, pH 7.4). The brains were kept in 4% paraformaldehyde for 48 hours at 4°C and then immersed in 30% sucrose for 36 hours at 4°C. Coronal sections of 35 µm thickness were obtained using a cryostat (Leica CM1520) and stored free-floating in TBS buffer (0.1 M Trizma Base, 0.9% NaCl, pH 7.4; Sigma, St. Louis, USA). Sections selected for immunofluorescence were washed six times with TBS (Sigma, St. Louis, USA) for 5 minutes. Next, three 10-minutes per wash, followed by epitope exposure using 88% formic acid (Sigma, St. Louis, USA) for 5 minutes. Next, three 10-minute washes were performed with TBS solution plus 0.1% Triton (Sigma, St. Louis, USA), followed by incubation in blocking solution (0.1 M TBS, pH 7.4, 0.1% Triton, and 5% BSA; Santa Cruz Biotechnology, Texas, USA) for 30 minutes. Sections were then incubated with anti-mouse primary antibody 6E10 (1:500, BioLegend, Princeton, USA; catalog number SIG-39300), directed against amino acids 1–16 of Aβ, in a blocking solution for 24 hours at 4°C with agitation. Six 10-minute washes were performed with TBS before incubation with anti-mouse FITC secondary antibody (1:250, GenTex, Irvine, USA; catalog number GTX20286) for 1 hour with agitation in blocking solution, protected from light at room temperature. Three 10-minute washes with TBS were followed by a 30-second exposure to 0.3 μM DAPI (Invitrogen, Eugene, OR, USA) in TBS, followed by three more 10-minute washes with TBS. Finally, sections were mounted on Superfrost® Plus slides (Fisher Healthcare, Pittsburg, USA) using a fluorescence mounting medium (Dako, Carpinteria, USA). For Thioflavin S (ThioS) staining, free-floating sections were washed three times in PBS for 5 min and incubated in 0.5% ThioS (T1892; Sigma-Aldrich) prepared in 50% ethanol for 8 min protected from light. Sections were differentiated in two changes of 50% ethanol for 1 min each, washed three times in PBS for 5 min, mounted onto glass slides, and coverslipped using fluorescence mounting medium.

### Photomicrographs

Representative microphotographs of immunofluorescence-processed tissue from the CA1 area of the hippocampus were taken with a Leica DM 6000 CFS microscope at 20x magnification. Images were acquired using a filter (λ_ex = 488 nm; λ_em = 524 nm). A maximum Z-stack projection was performed using ImageJ software. Brightness and contrast were adjusted uniformly across all images. All the processed images were saved in TIF format. A pseudo-color was applied to each processed confocal image based on the conjugated fluorophore used. For the quantification of Aβ-positive signal, immunolabeled sections were analyzed unilaterally and in a counterbalanced manner using a Leica DM 6000 CFS microscope. Sections were first viewed with a 10x objective to locate the dorsal CA1 hippocampus. We then switched to the 20x objective and acquire an average of 14 focal planes with a 3 µm z-step, covering the full 35 µm of the section thickness. Employing Image J software, we performed a maximum Z-stack projection for 4 sections per mouse. Z-stack projected images were converted to 8-bits format and processed using a thresholding function (Triangle method) to quantify the total of positive areas, applying a circularity range of 0 to 1 to define included particles. We quantify the percentage of total Aβ-positive area in CA1. Sections were selected along anteroposterior axis (approximately at ∼2.0 to ∼2.8 mm relative to Bregma) to obtain a longitudinal measure of the dorsal hippocampus for each treated group.

### Object location memory

The object location memory (OLM) protocol was conducted as previously described^25^ in a wooden arena (33 × 33 × 30 cm) with an epoxy resin finish. One wall contained a black-and-white striped contextual cue (5 × 30 cm; 1-cm-wide stripes). Two identical Lego® block figures, positioned 6.5 cm from the arena walls, served as stimulus objects. The location designated as the familiar location (FL) or novel location (NL) during the test and their spatial positions within the arena were counterbalanced across animals. The arena was illuminated at 18–20 lux. Animals were habituated to the experimental arena without stimulus objects for 3 days. Subsequently, mice underwent two acquisition sessions in which both objects remained in the same spatial configuration. Twenty-four hours after the last acquisition session, long-term memory (LTM) was assessed by moving one object to a novel location (NL), while the other remained in its original, familiar location (FL). Each session lasted 10 min and was conducted at the same time of day, with one mouse tested at a time. For the weak OLM protocol, animals underwent a single 5-min acquisition session. Object exploration and locomotor activity were quantified using ANY-maze software. Memory performance was expressed as a recognition index calculated separately for each location as follows: recognition index = X/(FL + NL), where X represents the exploration time at either the FL or NL, and FL + NL represents the total object exploration time. All OLM sessions were recorded at 30 frames/s using a webcam and Debut Video Capture software (NCH Software, USA).

### Local field recordings

All electrophysiology recordings were performed in an independent cohort of 3xTg-AD and WT mice (n = 5), which underwent chronic systemic treatment (20 days) with vehicle (n = 9), benzodioxole (n = 8), and catechol solutions (n = 10). Mice were anesthetized with an intraperitoneal injection of sodium pentobarbital (60 mg/kg) and placed in a stereotaxic apparatus. Four stainless steel wire electrodes (0.1 mm diameter, Teflon-coated, Biomedical Instruments, Germany) were then implanted. A monopolar recording electrode was inserted into hippocampal CA1 (anteroposterior (AP)= −2.20 mm, mediolateral (ML) = +1.4 mm, dorsoventral (DV)= −1.0 mm to −1.50 mm). A bipolar stimulation electrode was placed in hippocampal CA3 (AP = −1.50 mm, ML = −2.0 mm, DV = −1.0 mm to −1.50 mm). Reference and ground electrodes were placed separately in the cortex, at the same coordinates (AP = 0.0 mm, ML = −1.5 mm, DV = 0.0 mm). To measure synaptic activity in CA1, we analyzed the field excitatory postsynaptic potential (fEPSP) slope. Baseline responses were elicited by low-frequency stimulation (0.25 Hz) with single biphasic square wave pulses of 0.25 ms duration per half-wave. Various stimulation intensities were tested to determine the maximum fEPSP slope. Baseline responses evoking 50% of the maximum fEPSP slope were recorded every 4 seconds for 15 minutes to ensure a stable baseline (fEPSP slope ±10%). LTP was induced by high-frequency stimulation of the Schaffer collaterals (HFS, three trains of 100 pulses at 100 Hz with 20 seconds between trains). After recording for one hour, all data was digitized and stored using Data Wave software (Sci-works, USA).

### Microdialysis

For microdialysis experiments, a guide cannula was unilaterally implanted above the CA1 region of the hippocampus (AP = –3.0 mm, ML = ±2.0 mm, DV = –1.5 mm relative to bregma, with a 25° frontal angle), as previously described ^25^. Mice were habituated to the microdialysis chamber for two consecutive days prior to the experiment (45 minutes per day). Microdialysis was performed using a semipermeable cuprophane membrane (2 mm length, 20 kDa cutoff; CMA Microdialysis, Kista, Sweden), inserted through the guide cannula. Physiological Ringer’s solution (118 mM NaCl, 4.7 mM KCl, 2.5 mM CaCl₂, 1.2 mM MgSO₄) was perfused through a CMA 100 microinjection pump (CMA Microdialysis, Kista, Sweden) at a constant flow rate of 0.25 μL/min. Each fraction was stabilized by the addition of 1 μL of an antioxidant solution containing 25 mM L-ascorbic acid, 27 mM Na₂ EDTA, and 1 M acetic acid. After a 30-minute stabilization period, seven consecutive 4 μL fractions were collected and analyzed separately; the average concentration of neurotransmitters was then reported.

### Neurotransmitter analysis

All samples were further analyzed by capillary electrophoresis, following our previously described protocol ^26^. Prior to analysis, samples were derivatized with FQ ([3-(−2-furoyl) quinoline-2-carboxyaldehyde], (FQ, 16.67 mM, Molecular Probes; Invitrogen, USA). Adding this compound promotes the binding with primary amines found in various molecules, including certain neurotransmitters, facilitating the formation of fluorescent derivates detectable by laser excitation (λ = 488 nm). This chemical reaction was catalyzed by 2 μL KCN (24.5 mM) in borate buffer (10 mM, pH 9.2) with the inclusion of 1 μL of an internal standard (0.075 mM, O-methyl-L-threonine; Fluka, USA). The solution was heated at 65°C for 15 minutes while shielded from light. Neurotransmitters were detected using laser light within a capillary electrophoresis system (P/ACE MDQ, Beckman Coulter; Pasadena, USA). The separation of neurotransmitters relies on a micellar electrokinetic chromatography technique. The samples were hydro-dynamically injected into the capillary system using a borate buffer (borates 35 mM, sodium dodecyl sulfate 25 mM, and 13% HPLC-grade methanol level, pH 9.6) at a pressure of 0.5 psi for 5 seconds. Separation of each molecule occurred at 20 kV. The LIF-laser system (λ = 488 nm, argon-ion) both excited and detected all molecules during migration. The emitted fluorescence was depicted in an electropherogram and analyzed using 32 Karat software, version 8.0 (Beckman Coulter, USA). All data results expressed concentrations of basal extracellular neurotransmitters.

### Stereotaxic Surgery and Intracerebral Drug Administration

All mice were anesthetized with isoflurane (1%-2% in oxygen at 1.0 L/min) and secured in a stereotaxic apparatus (RWD Life Science or KOPF®, USA). Intrahippocampal drug administration was performed using a microinjection pump (Cole-Parmer®) to deliver 0.5 μL of the treatment solution into the CA1 region of the hippocampus, at a rate of 0.25 μL/min. Coordinates relative to bregma, based on the Allen Mouse Brain Atlas (2008), were as follows: AP = −2.5 mm, ML = +1.5 mm, and DV = −1.4 mm from the dura. For the motor cortex, we infused the same volume (0.5 μL), at a rate of 0.25 μL/min. Stereotaxic coordinates were as follows: AP = +1.5, ML = +0.5, and DV = −2.0 mm. Mice received unilateral administration of one of the following compounds: dopamine (1.14 µg of 3,4-dihydroxyphenethylamine), catechol (0.82 µg of 1,2-dihydroxybenzene), or benzodioxole (0.91 µg of 1,3-benzodioxolane), all purchased from Sigma (St. Louis, USA). For behavioral test, intrahippocampal of catechol compound infusion was performed through two placed cannula guide AP = −2.5 mm, ML = +1.5 mm, and DV = −1.0 mm from the dura (0.82 µg of 1,2-dihydroxybenzene). Doses were selected to be molar-equivalence to catechol, based on previous in vitro studies ^5^. All compounds were dissolved in a vehicle solution of 0.9% NaCl with 5% DMSO.

### Stereological quantification

Immunofluorescence-stained sections were used for unbiased stereological quantification of Aβ-positive cells in the CA1 region of the hippocampus. Serial coronal sections encompassing the infusion site were selected based on the theoretical CA1 injection coordinate (AP = −2.5 mm) were systematically sampled. Six sections per hemisphere were analyzed at a section sampling interval of 1:5 (i.e., every fifth serial section). Aβ-positive cells were quantified using the optical fractionator method with Stereo Investigator software (MicroBrightField, Vermont, USA) coupled to an Olympus BX-51WI spinning-disk confocal microscope (Olympus Corporation, Tokyo, Japan) located in the Microscopy Core Facility of the IIBO-UNAM (RRID: SCR_022204). The CA1 region was delineated using a 4× objective, and cell counting was performed using a 60× water-immersion objective (UPLSAPO). A systematic random sampling grid of 150 × 150 μm and a counting frame of 65 × 65 μm were used. The optical disector height was 25 μm, and tissue thickness was measured at the counting sites to account for variations in mounted section thickness. Guard zones were applied to avoid sampling artifacts at the section surfaces. Only cells exhibiting cytoplasmic Aβ immunoreactivity were included in the analysis. Total Aβ-positive cell numbers were estimated by the optical fractionator according to N = ΣQ⁻ × (t/h) × (1/asf) × (1/ssf), where ΣQ⁻ represents the number of counted cells, t is the measured section thickness, h is the optical disector height, asf is the area sampling fraction, and ssf is the section sampling fraction. Sampling precision was assessed using the Gundersen coefficient of error (CE, m = 1), calculated independently for each stereological estimate. ThioS-positive amyloid pathology in CA1 was quantified using a systematic, stereology-based sampling approach across serial sections. The total area occupied by ThioS-positive structures and the number of ThioS-positive structures were quantified in the paired catechol- and vehicle-injected hemispheres.

### Statistical Analysis

Statistical analyses were performed according to experimental design. Multifactorial analysis of variance (ANOVA) was used to analyze neurotransmitter levels, one-way ANOVA was used for behavioral and histological comparisons involving independent groups, and two-way ANOVA was used to analyze body weight. When appropriate, ANOVAs were followed by Fisher’s post hoc tests. For experiments involving within-animal comparisons between hemispheres, data were analyzed using paired two-tailed Student’s t-tests. Comparisons involving independent groups were analyzed using unpaired two-tailed Student’s t-tests when appropriate. Statistical significance was set at p < 0.05 and is indicated as *p < 0.05, **p < 0.01, and ***p < 0.001. Data are presented as mean ± SEM. The precision of the stereological estimates was assessed using the Gundersen coefficient of error (CE, m = 1), calculated separately for each hemisphere. Gundersen CE values ranged from 0.05 to 0.10 across stereological estimates.

## Results

### Chronic systemic treatment with catechol reduces Aβ deposits in the dorsal hippocampal CA1 region

Catechol-containing molecules have been shown *in vitro* to interfere with Aβ aggregation ^4,5,10^. To test whether these effects extend to an in vivo setting, we first determined the effective treatment parameters by testing both 5- and 10-mg/kg systemic treatment doses in 12–14-month-old 3xTg-AD mice for 20 days (**Figure 1A and S1A).** After that, we found no change in body weight between 5- or 10-mg/kg catechol systemic treatment doses (**Figure S1B**). Aβ immunolabeling showed that 5 mg/kg, unlike 10 mg/kg, did not reduce the total Aβ-positive area in CA1 (**Figure S1C-D**). Based on these findings, 10 mg/kg was selected for subsequent experiments, as this dose reaches the brain while remaining well below the reported median convulsive dose of 40.7 mg/kg ^27,28^. Next, we examined the systemic effects of catechol, the non-hydroxylated structural analog benzodioxole, and vehicle on body weight and hippocampal Aβ aggregation in aged 3xTg-AD mice. Body weight remained stable throughout the experimental period in the benzodioxole- and vehicle-treated groups. (two-way repeated-measures analysis of variance, (ANOVA) F _(40, 50)_= 1.502, p = NS; **Figure 1B**), and the immunohistochemistry analysis showed a significant reduction of Aβ-positive area in the dorsal CA1 region of catechol-treated mice compared to vehicle- or benzodioxole-treated groups (one-way ANOVA, F _(2,13)_ = 9.638, p < 0.05; post-hoc test showed vehicle vs. catechol, p < 0.01; benzodioxole vs. catechol, p < 0.05; vehicle vs. benzodioxole, p = NS; **Figure 1C–D**). Finally, we examined a shorter, 16-day systemic treatment regimen. After 16 days, the Aβ-positive signal was significantly reduced in the motor cortex (t(8) = 4.543, p < 0.01; data not shown), but not in the hippocampal CA1 region (t(8) = 1.119, p = NS; data not shown). Together, these findings indicate that systemic catechol administration reduces Aβ burden in the dorsal hippocampal CA1 region of aged 3xTg-AD mice in a dose- and treatment duration-dependent manner.

**Figure 1.**
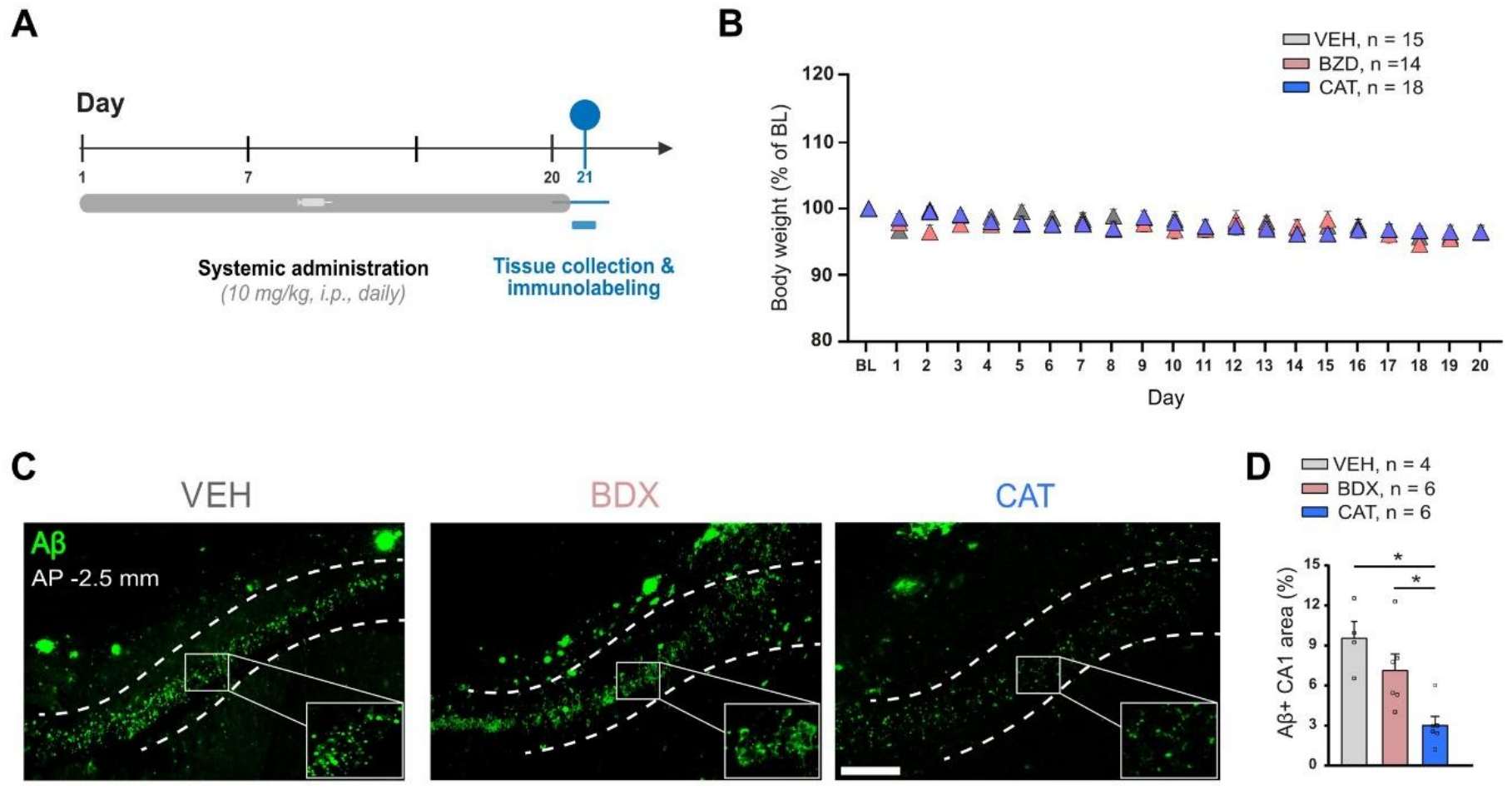
Systemic catechol treatment reduces Aβ+ signal in the dorsal hippocampus without affecting body weight in 3xTgAD mice. **(A)** Timeline of chronic systemic treatment in 3xTgAD mice over 20 days. **(B)** Percentage change in body weight across treatment days relative to baseline for vehicle (VEH), benzodioxole (BDX), and catechol (CAT) groups. **(C)** Representative TILE imaging of CA1-subiculum Aβ+ immunostaining (green) for each treatment group (VEH, BDX, CAT). **(D)** Quantification of total Aβ+ signal area following 20 days of treatment. Only CAT treatment significantly reduced Aβ+ signal compared to VEH. Scale bar: 100 µm. All values represent mean ± SEM. *p < 0.05 vs. VEH.

### Catechol chronic treatment restores the object location memory in 3xTg-AD mice

Although chronic systemic treatment with catechol reduces Aβ positive area in the dorsal hippocampus, it remains unclear whether treatment with the catechol moiety contributes to cognitive improvement *in vivo*. To answer this question, we treated a new cohort of 12-14-month-old 3xTg-AD mice with either catechol or benzodioxole and evaluated their performance in an OLM task (**Figure 2A**). To evaluate the cognitive consequences of the catechol compound, we began the acquisition period on day 19 of systemic administration and performed the long-term memory (LTM) test on the 21st day (24 hours after the last treatment administration; **Figure 2B**). Our analysis shows no significant difference in the time that mice spent exploring either the familiar object location (FL) or the novel object location (NL) on acquisition day 1 (t-student test for FL vs. NL to the WT, t _(7)_ = 0.234, p = NS; vehicle, t _(9)_ = 1.677, p = NS; benzodioxole, t _(10)_ = −0.934, p = NS; and catechol-treated mice, t _(11)_ = 1.731, p = NS; **Figure 2C**). Similarly, on the second day of acquisition no significant differences in exploration time between the FL and NL was found across all treated groups (t-student test between FL vs. NL for the WT, t _(7)_ = −1.213, p = NS; vehicle, t _(9)_ = 0.232, p = NS; benzodioxole, t _(10)_ = −0.337, p = NS; and catechol mice, t _(11)_ = 1.306, p = NS; **Figure 2C**). These findings indicate that treatment did not alter baseline exploration or spatial preference during acquisition, supporting a memory-specific interpretation of subsequent OLM differences. At the LTM test day shows that 3xTg-AD 10 mg/kg catechol-treated mice, but not 5 mg/kg (**Figure 2C and S1E**), as well as benzodioxole- or vehicle-treated mice, spent more exploration time for the NL (t-student test showed difference for FL vs. NL for WT, t _(7)_ = −6.124, p < 0.001; no difference for vehicle solution group, t _(9)_ = −0.626, p = NS; and benzodioxole treated mice FL vs. NL, t _(10)_ = −0.628, p = NS; and differences for FL vs. NL to catechol mice, t _(11)_ = −2.645, p < 0.05; **Figure 2C**). The representative track and heat maps provide a qualitative view of the spent time and behavioral trajectories on the test day (**Figure 2D**). Additionally, no significant difference was detected between male and female catechol-treated mice at the LTM test (NL exploration: males vs. females, *t*(10) = 1.549, *p* = NS; **Figure S2A–D**). When analyzed separately by sex, catechol-treated males showed a significant preference for the novel location (FL vs. NL: *t*(5) = −4.332, *p* < 0.01), whereas this preference did not reach significance in females (*t*(5) = −0.729, *p* = NS; **Figure S2C,D**). WT males and females showed significant novel-location preference, whereas vehicle- and benzodioxole-treated groups did not. Consistent with the dose-dependent effect observed above, mice treated with 5 mg/kg catechol showed no significant novel-location preference during the LTM test (**Figure S1E**).

**Figure 2.**
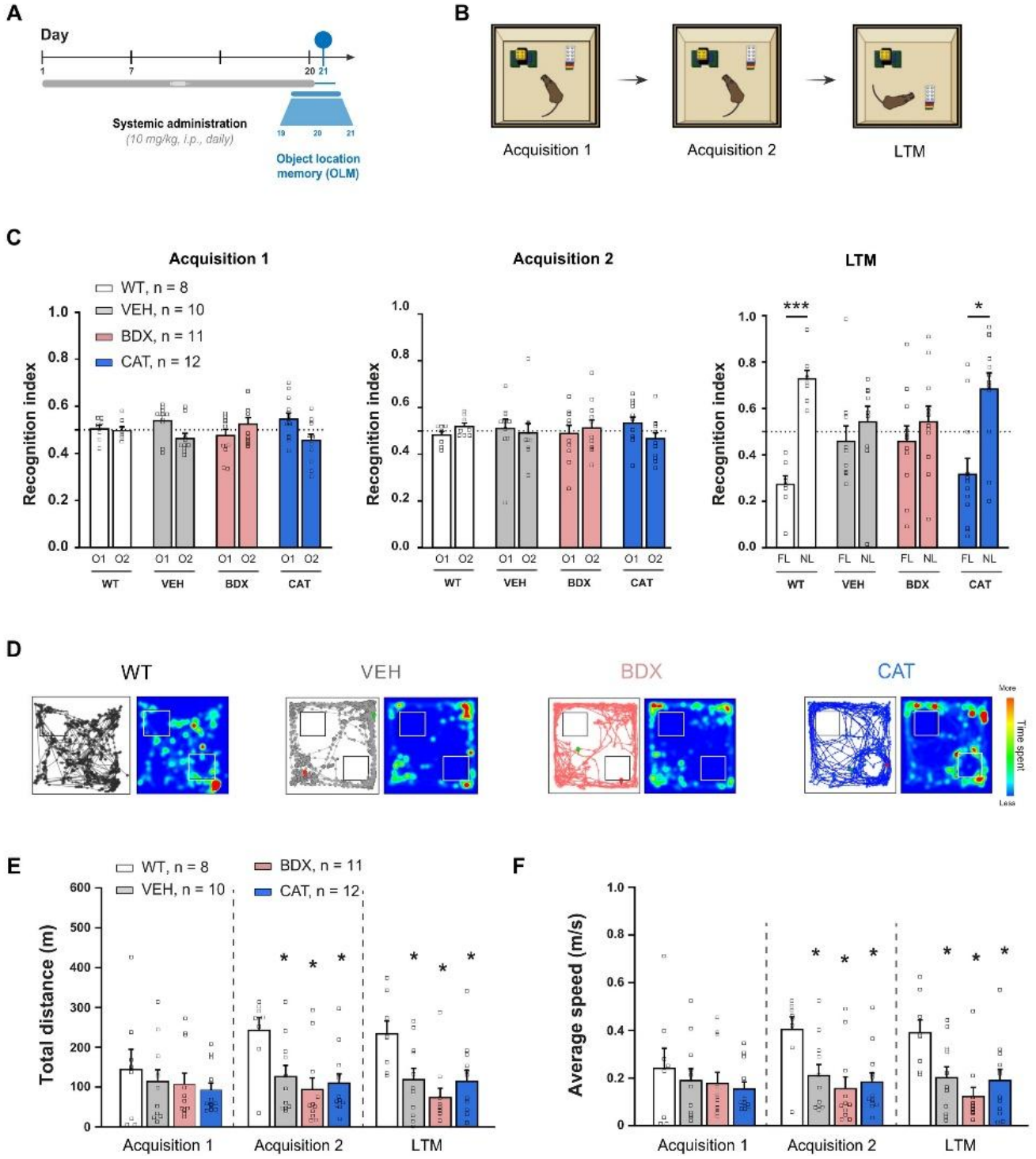
Intraperitoneal catechol administration, but not benzodioxole, restores object-location memory in 3xTgAD mice. **(A)** Timeline of chronic systemic treatment via intraperitoneal (i.p.) injection of vehicle (VEH), benzodioxole (BDX), or catechol (CAT). **(B)** Task schematic of the Object-Location Memory (OLM) test. **(C)** Recognition index (RI) during acquisition phases 1 and 2, with Object 1 (O1) and Object 2 (O2) in their original locations, showing no location preference (RI ≈ 0.5). When one object was moved from its familiar location (FL) to a novel location (NL) during the long-term memory (LTM) test, RI increased significantly only in the WT and CAT-treated groups (paired t test, FL vs. NL within each experimental group; ***p < 0.001; *p < 0.05 vs. RI = 0.5), whereas no significant differences were observed in the VEH and BDX groups. **(D)** Representative heatmaps and tracking trajectories during the OLM test. **(E)** Total distance traveled across all OLM sessions. **(F)** Average velocity during each OLM session. All values represent mean ± SEM. *p < 0.05, **p < 0.01 vs. WT (one-way ANOVA).

We also measured the total distance and average speed across the OLM task. Our analysis shows no difference in the total distance traveled between WT- and all treated-groups for the acquisition day 1 (one-way ANOVA, *F* _(3, 38)_ = 0.454, p = NS), but showed a significant difference for the acquisition day 2 (one-way ANOVA, F _(3, 38)_ = 4.868, p < 0.01) and the LTM test (one-way ANOVA, F _(3, 38)_ = 5.138, p < 0.01; **Figure 2E**) without showed significant changes between all 3xTgAD treated groups. Finally, we did not observe any change in mean speed velocity between WT and all treated groups across the acquisition day 1 (one-way ANOVA, F _(3, 38)_ = 0.455, p = NS), but found a significant difference for the acquisition day 2 (one-way ANOVA, F _(3, 38)_ =4.855, p = <0.01) and the LTM test in both 10 mg/kg mice groups (one-way ANOVA, F _(3, 38)_ = 5.203, p < 0.01; **Figure 2F**) depicting differences between WT and 3xTgAD treated groups, as well as within the 5 mg/kg catechol-treated mice group (**Figure S1F-G**). Our observations suggest that chronic treatment with catechol, but not benzodioxole, can restore spatial recognition memory in old 3xTg-AD mice in a dose-dependent manner without affecting motor function or weight.

### Chronic treatment with catechol, but not benzodioxole, improves synaptic plasticity

Synaptic plasticity in the hippocampus is essential for consolidating memories and updating stored information ^18,29^. Numerous studies have shown that the processes underlying synaptic plasticity decline as AD pathology progresses in both patients and transgenic models, particularly in the hippocampus ^23,30^. Our results indicate that chronic treatment with 10 mg/kg, but not 5 mg/kg, catechol reduces Aβ accumulation and is related to an improvement of spatial memory in an OLM task. Therefore, we hypothesized that chronic treatment with catechol could rescue synaptic plasticity deficits in the hippocampus of 3xTg-AD mice. To test this hypothesis, we administered either vehicle, benzodioxole, or catechol, both 5 mg/kg and 10 mg/kg to 12- to 14-month-old 3xTg-AD mice for 20 days (**Figure 3A and S3A**). Following this treatment, we used high-frequency stimulation to test the LTP pattern in anesthetized animals. (**Figure 3B and S3B**). Electrophysiological recordings show that 3xTg-AD mice are chronically treated with catechol at 10 mg/kg, but not 5 mg/kg, display LTP CA3 to CA1 pathway similar to the WT mice group. In contrast, vehicle and benzodioxole-treated 3xTg-AD mice display a gradual LTD-like response (one-way ANOVA, F _(3, 28)_ = 4.212, p < 0.05; the post hoc test showed differences between WT vs. vehicle-treated mice, p < 0.05; WT vs. benzodioxole-treated mice, p < 0.05; CAT vs. vehicle-treated mice, p < 0.05; and catechol vs. benzodioxole-treated mice, p < 0.05, with no differences between WT vs. catechol-treated group, p = NS, and benzodioxole- vs. vehicle-infused group, p = NS; **Figure 3C-D and S3C-D**). These results indicate that catechol, but not benzodioxole or vehicle, improves spatial recognition memory in a dose-dependent manner, restoring performance toward that observed in WT mice.

**Figure 3.**
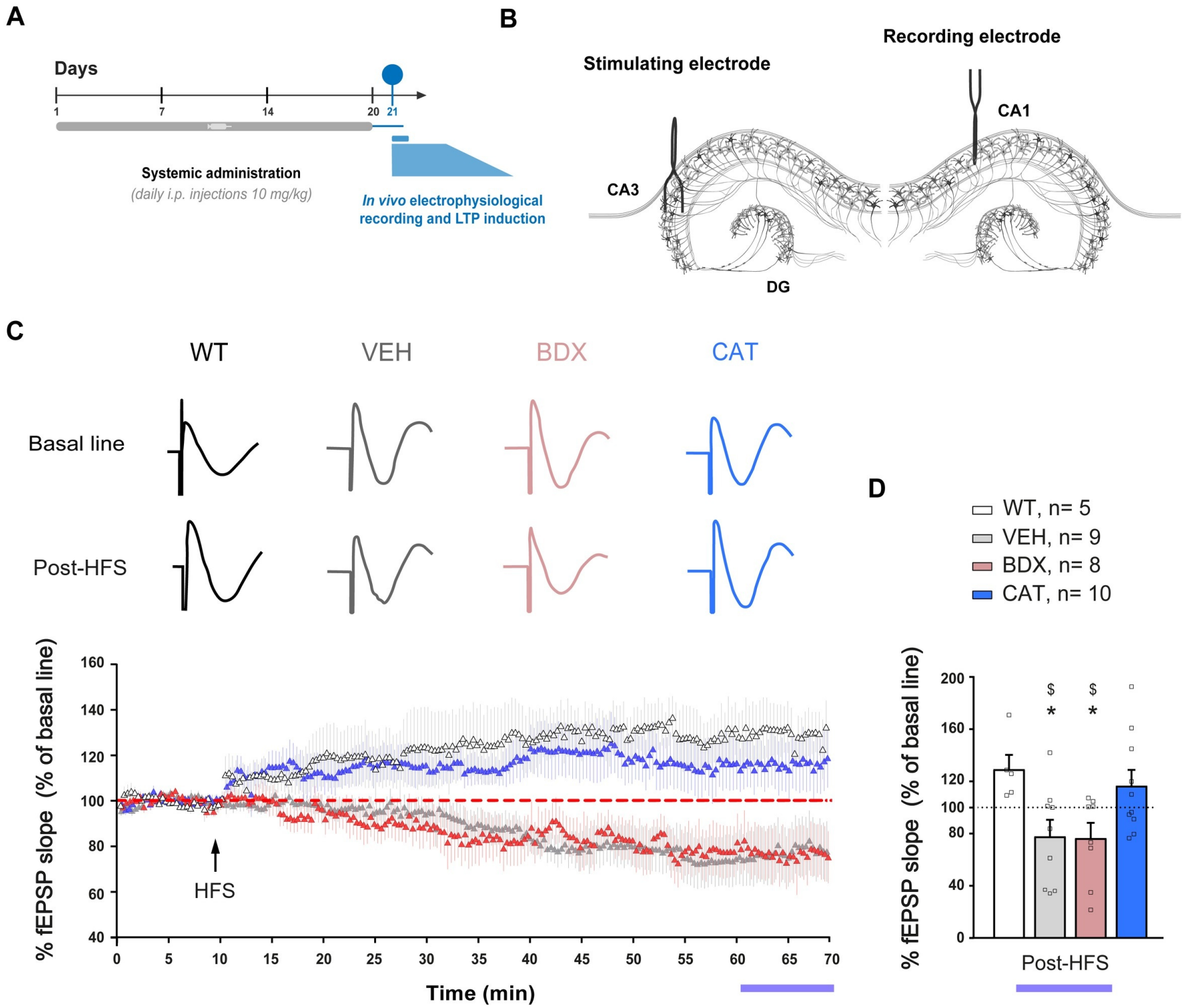
Chronic catechol treatment, but not benzodioxole, restores synaptic plasticity in the Schaffer collaterals–CA1 pathway. **(A)** Timeline of the 20-day chronic systemic (i.p.) treatment with vehicle (VEH), benzodioxole (BDX), or catechol (CAT) in 3xTgAD mice, and untreated wild-type (WT) controls. **(B)** LTP induction protocol in the Schaffer collaterals–CA1 pathway. **(C)** Representative traces showing fEPSPs before and after tetanic stimulation to induce LTP in WT and 3xTgAD mice treated with VEH, BDX, or CAT (calibration: 0.5 mV, 10 ms). **(D)** Time course of the fEPSP slope (%) after LTP induction, and quantification of the last 10 min of recording (purple bar). All values represent mean ± SEM. *p < 0.05 vs. WT; ^$^p < 0.05 vs. CAT.

### *Dopaminergic activity in the dorsal hippocampus is restored by catechol but not by* its structural analog

We next evaluated whether chronic catechol treatment alters extracellular neurotransmitter levels in the dorsal hippocampus. To measure extracellular neurotransmitter levels, we performed in vivo microdialysis in 3xTg-AD mice chronically treated with vehicle, benzodioxole, or catechol (Figure 4A–B). Basal extracellular dopamine levels differed among treatment groups (one-way ANOVA, F(2,15) = 4.896, p = 0.023). Post hoc analysis showed higher dopamine levels in catechol-treated mice than in both benzodioxole-treated (t(15) = −2.947, p < 0.05) and vehicle-treated mice (t(15) = −2.532, p < 0.05), whereas vehicle- and benzodioxole-treated groups did not differ (Figure 4C). Comparisons with the e control WT group revealed no significant differences in basal dopamine levels for vehicle-, benzodioxole-, or catechol-treated 3xTg-AD mice (Welch’s unpaired t-tests, all p > 0.05). In contrast, systemic treatment did not significantly alter extracellular norepinephrine (one-way ANOVA, F(2,17) = 0.502, p = 0.614; Figure 4D), glutamate (F(2,17) = 0.210, p = 0.813; Figure 4E), or GABA levels (F(2,17) = 0.236, p = 0.792; Figure 4F). Comparisons with WT showed no significant differences for glutamate or GABA (all p > 0.05). For norepinephrine, vehicle-, benzodioxole- and catechol-treated groups did not differ from WT. Together, these findings indicate that systemic catechol treatment selectively increases basal extracellular dopamine in the dorsal hippocampus of 3xTg-AD mice relative to vehicle and benzodioxole treatment, without significant treatment effects on norepinephrine, glutamate, or GABA.

**Figure 4.**
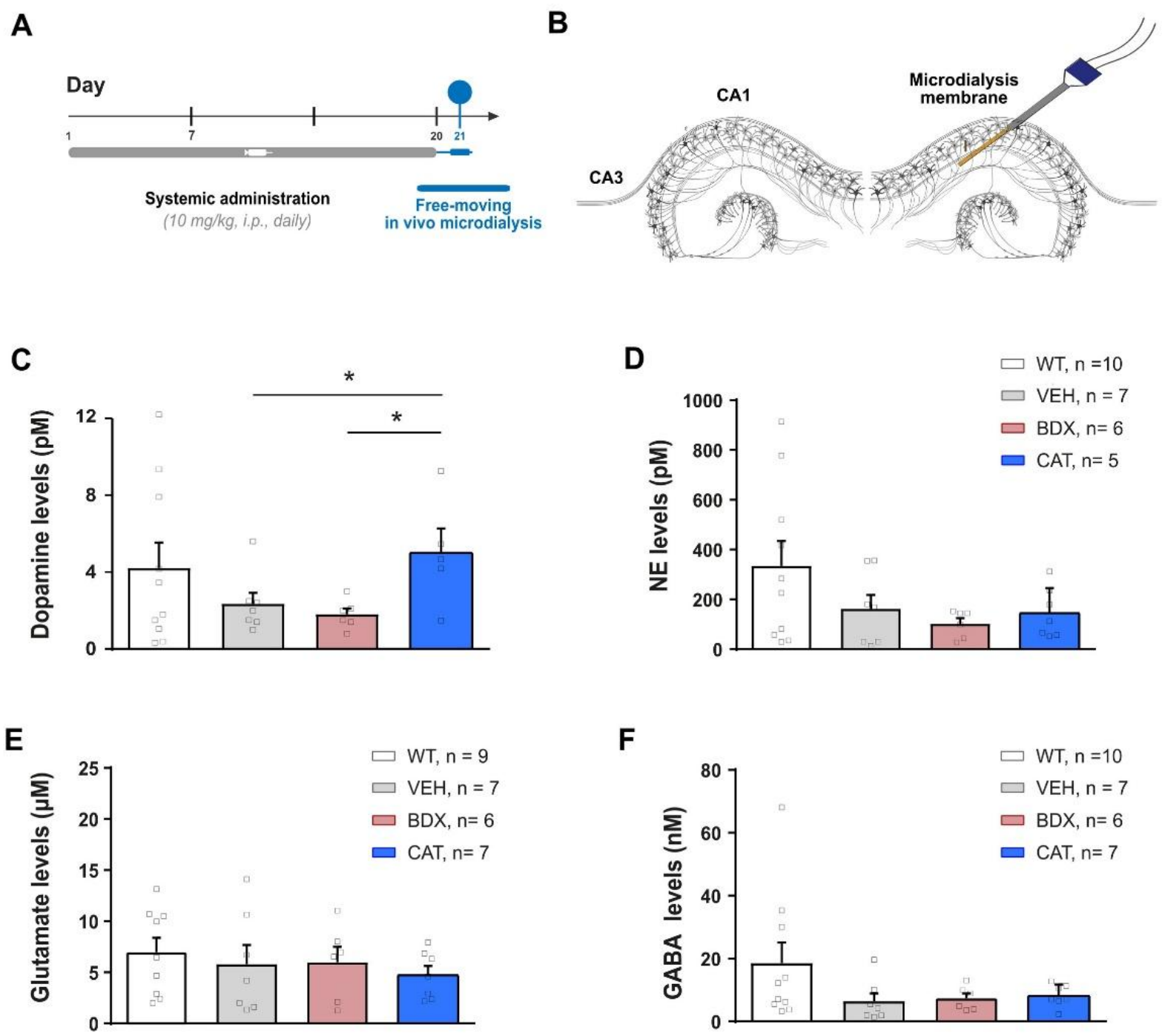
Chronic systemic treatment with catechol, but not its benzodioxole analog, selectively restores extracellular dopamine levels in the dorsal hippocampus. **(A)** Timeline of the 20-day chronic systemic (i.p.) treatment with vehicle (VEH), benzodioxole (BDX), or catechol (CAT). **(B)** Schematic of microdialysis probe placement in the CA1 region of the dorsal hippocampus, performed after chronic treatment in WT mice and in 3xTg-AD mice treated with VEH, BDX, or CAT. **(C–F)** Basal extracellular levels of dopamine (DA); **(C)**, norepinephrine (NE); **(D)**, glutamate (Glu); **(E)**, and γ-aminobutyric acid (GABA); **(F)** in the dorsal hippocampus. Data were analyzed by one-way ANOVA followed by post hoc test. All values represent mean ± SEM. *p < 0.05.

### Intraparenchymal administration of catechol and dopamine reduces Aβ nurden in the hippocampus of 3xTg-AD mice

Having established that 20 days of systemic catechol administration reduces Aβ deposition, improves memory, rescues synaptic plasticity, and restores dopaminergic activity, we next asked whether catechol could also produce more immediate effects on Aβ pathology. In vitro studies have shown that catechol and catechol-containing neurotransmitters, such as dopamine, directly interact with Aβ aggregates and disrupt their assembly ^4,5^. We therefore reasoned that local administration of catechol in vivo would test whether its benefits require prolonged exposure or can also result from direct short-term effects against Aβ. To address this, we infused equimolar concentrations of catechol, benzodioxole, dopamine, or vehicle into the dorsal hippocampus (**Figure 5A**). Twenty-four hours later, brains were collected, and Aβ-positive neuronal bodies were quantified stereologically in the CA1 region of the treated and contralateral hemispheres. Vehicle and benzodioxole infusions produced no effect (ipsilateral vs. contralateral for both vehicle-treated group, t _(4)_ = 0.14, p = NS; as well as benzodioxole, t _(4)_ = 2.36, p = NS; **Figure 5B-C**). In contrast, catechol infusion markedly reduced the number of Aβ-positive cells in the treated hemisphere (ipsilateral vs. contralateral brain side, t _(4)_ = 5.77, p = 0.01; **Figure 5D**). Similarly, dopamine infusion led to a significant reduction in intracellular Aβ positive cells (t _(4)_ = 3.03, p = 0.05; **Figure 5E**). The mean coefficient of error (CE, Gundersen m = 1) for CA1 stereological estimates was 0.05 ± 0.003 (vehicle), 0.07 ± 0.000 (benzodioxole), 0.07 ± 0.003 (catechol), and 0.08 ± 0.005 (dopamine), indicating adequate sampling precision. To independently corroborate the reduction in amyloid pathology using a method not based on Aβ immunoreactivity, we performed Thioflavin S (ThioS) staining in CA1 following local catechol administration (**Figure 6A-D**). Catechol significantly reduced the area occupied by ThioS-positive structures compared with the paired vehicle-injected hemisphere (paired two-tailed t-test, t _(4)_ = 3.307, p < 0.05; n = 5), whereas the number of ThioS-positive structures was not significantly different (t _(4)_ = 2.405, p = NS. Thus, ThioS staining independently corroborates the reduction in amyloid burden detected by 6E10 immunohistochemistry. Together, these results demonstrate that local infusion of catechol or dopamine is sufficient to reduce Aβ accumulation within 24 h, whereas benzodioxole has no effect. The rapid response observed, together with the independent reduction in ThioS-positive amyloid burden, supports a robust effect of the catechol structure on Aβ pathology.

**Figure 5.**
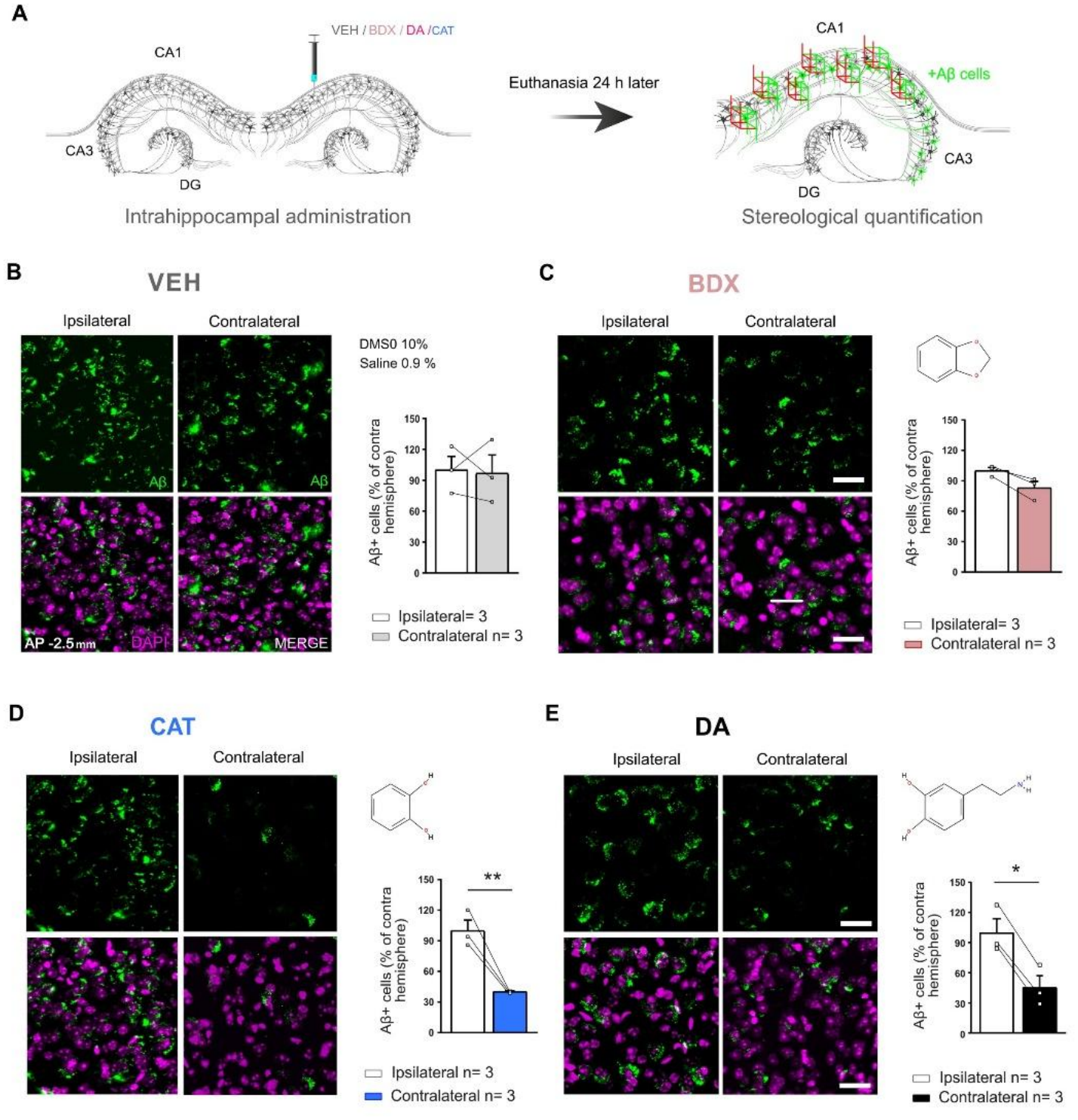
Intrahippocampal administration of catechol and dopamine, but not benzodioxole, decreases Aβ+ neuronal cells in the CA1 region. **(A)** Schematic representation of the unilateral intrahippocampal infusion of vehicle (VEH), benzodioxole (BDX), catechol (CAT), or dopamine (DA); right, bilateral stereological quantification of Aβ+ neuronal somata in the CA1 region 24 h after infusion. In each animal, the infused hemisphere was compared with the contralateral intact hemisphere. **(B–E)** Representative confocal images of the intact (left) and infused (right) hemispheres, with the corresponding percentage change in Aβ+ neuronal somata relative to the intact hemisphere, for VEH **(B)**, BDX **(C)**, CAT **(D)**, and DA **(E)**. Aβ+ soma, green; nuclei, magenta. Scale bar: 50 µm. All values represent mean ± SEM. *p < 0.05, **p < 0.01 vs. intact hemisphere.

**Figure 6.**
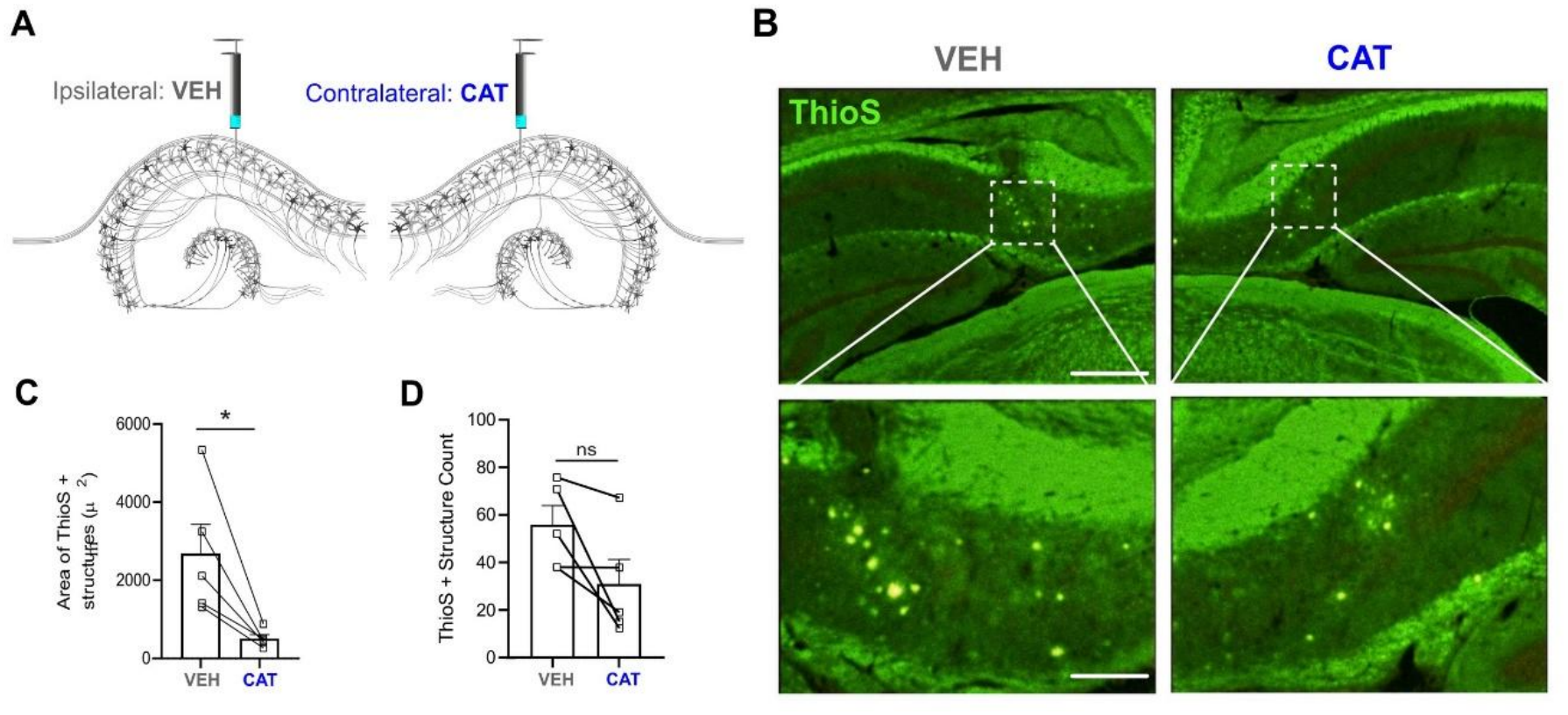
Catechol reduces Thioflavin S-positive amyloid burden in the hippocampus CA1 region of 3xTg-AD mice. **(A)** Schematic representation of the bilateral injection design. Vehicle (VEH) was administered into the ipsilateral hippocampus and catechol (CAT) into the contralateral hippocampus, allowing within-animal comparison of amyloid pathology. **(B)** Representative fluorescence micrographs of Thioflavin S (ThioS) staining in the CA1 region of VEH- and CAT-injected hippocampi. Dashed boxes in the upper panels indicate the regions shown at higher magnification in the lower panels. Scale bars = 100 μm (upper panels) and 20 μm (lower panels). **(C)** Quantification of the area occupied by ThioS-positive structures in CA1 showed a significant reduction in the CAT-injected hemisphere compared with the paired VEH-injected hemisphere. **(D)** The number of ThioS-positive structures was not significantly different between VEH- and CAT-injected hemispheres. Individual data points from the same animal are connected by lines. Data are presented as mean ± SEM; n = 5 mice. Statistical comparisons were performed using paired two-tailed Student’s t-tests. *p < 0.05; ns, not significant. VEH, vehicle; CAT, catechol; ThioS, Thioflavin S.

## Discussion

This study provides *in vivo* evidence that catechol treatment is associated with reduced hippocampal Aβ burden and recovery of synaptic and cognitive function in aged 3xTg-AD mice. Systemic catechol treatment reduced Aβ accumulation, rescued hippocampal long-term potentiation (LTP) and object-location memory (OLM), and selectively increased basal extracellular dopamine in the dorsal hippocampus. In contrast, benzodioxole, a structurally related analog lacking free hydroxyl groups, did not reproduce these effects, supporting an important contribution of the catechol moiety to the observed biological activity. Furthermore, direct intrahippocampal administration of catechol or dopamine reduced intracellular Aβ immunoreactivity within 24 h. Together, these findings extend previous *in vitro* evidence that catechol-containing molecules interfere with Aβ aggregation and support two non-exclusive mechanisms that may contribute to the *in vivo* effects observed here: a direct interaction of catechol or its oxidized derivatives with Aβ, and an indirect mechanism involving dopaminergic signaling and Aβ degradation (Figure 7).

**Figure 7.**
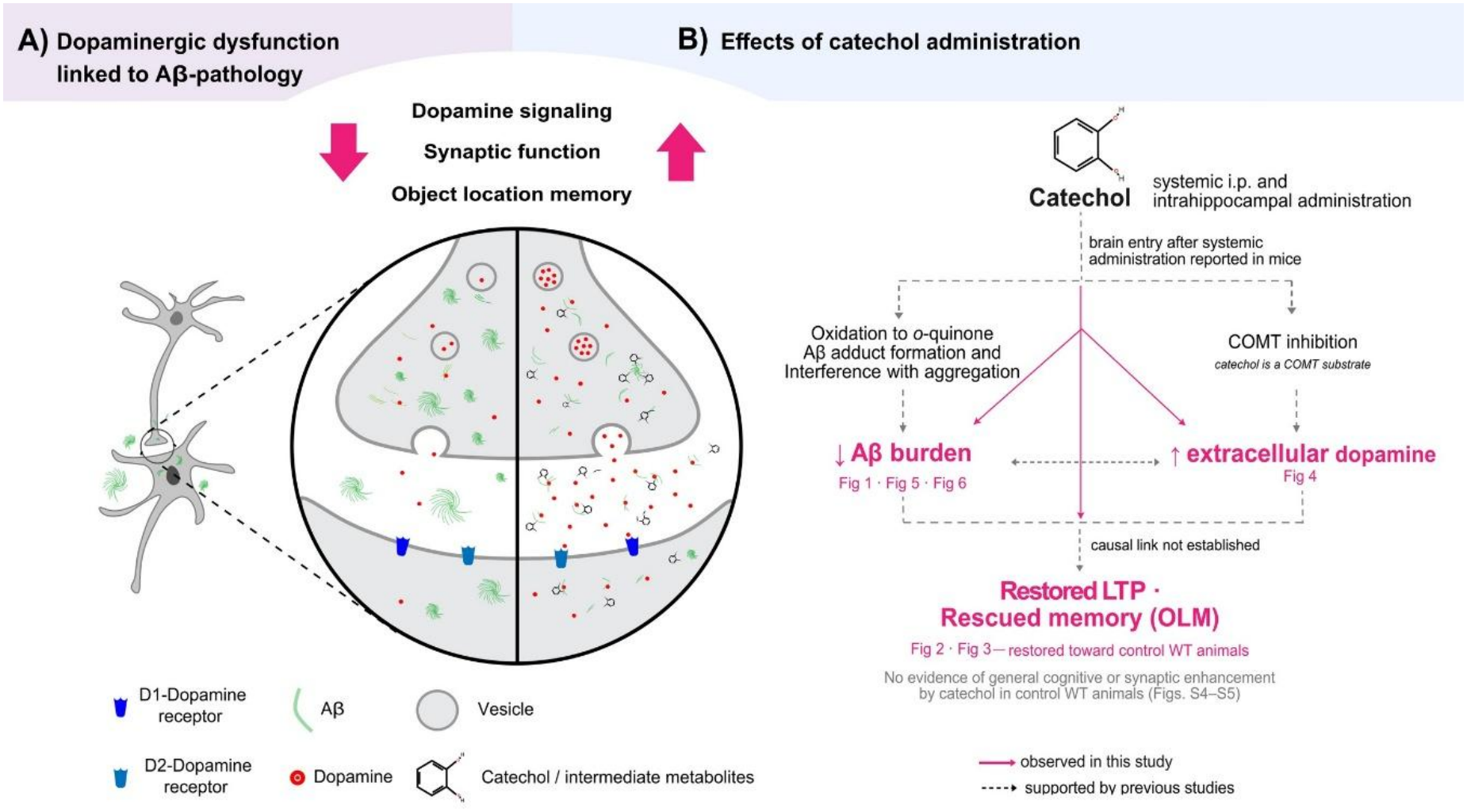
Schematic representation of the proposed effects of catechol on Aβ pathology. **(A)** Dopaminergic dysfunction associated with Aβ pathology in aged 3xTg-AD mice, characterized by reduced dopamine signaling, synaptic dysfunction, and impaired object-location memory (OLM). Dopamine-containing vesicles, dopamine D1 and D2 receptors (D1 and D2, respectively), dopamine, and amyloid-β (Aβ) species are represented. **(B)** Summary of the effects of catechol administration observed in the present study and potential mechanisms supported by previous studies. Catechol was administered systemically by intraperitoneal (i.p.) injection or intrahippocampally; systemically administered catechol has been reported to reach the mouse brain^31^. Two non-exclusive mechanisms may contribute to the observed effects. First, oxidation of catechol to o-quinone can promote catechol-quinone–Aβ adduct formation and interfere with Aβ aggregation, as reported in vitro ^4,5^. Second, catechol is a substrate of catechol-O-methyltransferase (COMT), and catechol-containing COMT inhibitors have been reported to increase extracellular dopamine and inhibit Aβ fibril formation^6,32^. Dopaminergic signaling can also promote neprilysin-mediated Aβ degradation^33^, providing a potential connection between increased extracellular dopamine and reduced Aβ burden; however, the relationship between these effects was not resolved in the present study. Likewise, although catechol treatment reduced Aβ burden, increased extracellular dopamine, restored long-term potentiation (LTP), and rescued OLM, causal relationships among these effects remain to be established. Intrahippocampal catechol altered neither weak-protocol OLM nor LTP in young wild-type (WT) mice (Figs. S4 and S5), providing no evidence of general cognitive or synaptic enhancement by CAT. Magenta solid arrows indicate effects observed in the present study; grey dashed arrows indicate mechanisms or relationships supported by previous studies but not directly tested here. Symbols represent dopamine-containing vesicles, dopamine, D1 and D2 dopamine receptors, Aβ species, and catechol or intermediate metabolites. Aβ, amyloid-β; COMT, catechol-O-methyltransferase; D1, dopamine D1 receptor; D2, dopamine D2 receptor; i.p., intraperitoneal; LTP, long-term potentiation; OLM, object-location memory; WT, wild-type.

An important consideration for interpreting the systemic experiments is whether peripherally administered catechol can access the brain. Previous pharmacological studies demonstrated that intraperitoneally administered catechol penetrates the mouse brain^31^, establishing that systemic administration does not preclude a direct central action of the molecule. Although brain catechol concentrations were not measured under the treatment conditions used here, the central effects observed after chronic systemic administration are therefore pharmacologically plausible. Moreover, the reduction in intracellular Aβ immunoreactivity following direct intrahippocampal catechol administration demonstrates that catechol can modulate Aβ accumulation locally within brain tissue. The absence of a comparable effect with benzodioxole further suggests that the free hydroxyl groups of the catechol structure contribute to this activity.

One potential mechanism involves oxidation of catechol to *o*-quinone and subsequent interaction with Aβ (Figure 7). Catechol derivatives inhibit Aβ fibril formation *in vitro*, and oxidation-dependent formation of catechol-quinone–Aβ adducts has been associated with this inhibitory effect ^4^. Consistently, Sato et al. demonstrated that oxidation of catechol-type flavonoids to *o*-quinones promotes covalent interaction with Lys residues of Aβ42 and suppresses aggregation ^5^. Anti-amyloidogenic effects have also been reported for catechol-containing compounds such as entacapone and tolcapone, which inhibit Aβ fibril formation and amyloid-associated toxicity ^6^. Our finding that catechol, but not benzodioxole, reduced Aβ burden is consistent with an important role for the free hydroxyl groups required for catechol oxidation. However, the present experiments do not demonstrate catechol–Aβ adduct formation *in vivo*, and therefore a direct molecular interaction should be considered a plausible mechanism rather than an established causal pathway.

A second, non-exclusive mechanism involves dopaminergic signaling. Catechol treatment selectively increased basal extracellular dopamine in the dorsal hippocampus relative to vehicle and benzodioxole treatment. COMT is an important route of catecholamine metabolism, and pharmacological COMT inhibition can alter dopamine metabolism in multiple brain regions ^32^. Notably, catechol-containing COMT inhibitors also display anti-amyloidogenic activity ^6^, raising the possibility that catechol metabolism, dopamine availability, and Aβ regulation may converge. However, COMT activity was not measured in the present study, and our results do not establish that the increase in extracellular dopamine resulted from COMT inhibition.

Increased dopaminergic signaling could itself contribute to reduced Aβ burden. Watamura et al. recently demonstrated that the dopaminergic system promotes neprilysin-mediated Aβ degradation in the brain^33^, providing a potential connection between the increased extracellular dopamine and reduced Aβ burden observed here (Figure 7). Nevertheless, this relationship remains inferential: the present study did not measure neprilysin activity or establish that increased dopamine mediated Aβ reduction. Conversely, reduced Aβ pathology could improve presynaptic function and thereby influence neurotransmitter availability, as Aβ oligomers can impair presynaptic transmitter release^34^. Thus, direct catechol–Aβ interactions and dopamine-dependent pathways should be considered complementary rather than mutually exclusive mechanisms.

The recovery of synaptic plasticity and memory provides functional context for these histological and neurochemical changes. Aβ-dependent disruption of dopaminergic neurotransmission can impair synaptic plasticity and memory, while hippocampal dopamine release contributes to recognition memory processing^19,25^. Here, chronic catechol treatment rescued LTP in the Schaffer collateral–CA1 pathway and improved OLM, whereas benzodioxole did not reproduce these effects. Previous studies with catechol-containing dopaminergic compounds are consistent with this relationship: apomorphine reduced intracellular Aβ and improved memory in 3xTg-AD mice ^22^, whereas levodopa improved learning and memory in an AD mouse model ^23^. More recently, enhancement of hippocampal catecholaminergic signaling was shown to restore spatial memory in an AD mouse model ^35^. Nevertheless, the present data do not establish a linear sequence in which Aβ reduction leads to increased dopamine and subsequently restores LTP and memory. These outcomes may instead represent parallel or interacting consequences of catechol treatment.

The experiments in young WT mice provide an important control for this interpretation. Intrahippocampal catechol did not improve OLM under a weak training protocol or enhance LTP (Figures S4 and S5), providing no evidence that catechol acts as a general cognitive or synaptic enhancer. Rather, its beneficial effects were observed in the context of established pathology in aged 3xTg-AD mice. This distinction is relevant because both reduced Aβ burden and altered dopaminergic signaling could contribute to the recovery of compromised hippocampal function without necessarily enhancing function under physiological conditions.

The potential translational relevance of these findings is supported by emerging human observations. In a retrospective analysis of the National Alzheimer’s Coordinating Center Uniform Data Set, exposure to levodopa/carbidopa was associated with lower CSF concentrations of Aβ, phosphorylated tau, and total tau, as well as reduced progression from mild cognitive impairment to dementia; comparable associations were not observed with other antiparkinsonian medications ^24^. Because this was an observational study, these findings do not establish a therapeutic effect or demonstrate that the catechol structure mediates the association. Nevertheless, together with previous preclinical evidence ^22,23^ and the present findings, they support further investigation of catechol-containing molecules as a structural framework for interventions targeting both protein aggregation and neurotransmitter dysfunction in AD.

## Limitations and future directions

Although reduced amyloid burden was supported by two complementary histological approaches, the present study does not determine which soluble or insoluble Aβ species are preferentially affected by catechol. Biochemical quantification of Aβ40 and Aβ42 will be important to further define this effect. Likewise, our experiments do not establish whether catechol acts through direct interaction with Aβ or through indirect cellular, metabolic, or neurochemical mechanisms. The accompanying improvements in memory and synaptic plasticity, together with increased extracellular hippocampal dopamine, support the functional relevance of the effect but do not resolve its molecular basis. Sex-dependent effects also require further study. Aβ pathology follows sex- and age-dependent trajectories in the 3xTg-AD model, with substantial differences in amyloid accumulation between age-matched males and females^36^. Consequently, animals of the same chronological age may represent different pathological stages, complicating interpretation of treatment responses. Resolving whether catechol efficacy depends on sex, pathological stage, or their interaction will require age-stratified studies with parallel characterization of amyloid burden in both sexes.

## Conclusions

Our findings demonstrate that systemic catechol treatment reduces hippocampal Aβ burden and restores synaptic plasticity and recognition memory in 3xTg-AD mice with established pathology. The absence of comparable effects after treatment with benzodioxole supports an important contribution of the free hydroxyl groups of the catechol moiety to these actions. In addition, local hippocampal administration of catechol and dopamine was associated with reduced intracellular Aβ immunoreactivity, indicating that catechol-containing molecules can modulate Aβ accumulation within brain tissue. However, the present experiments do not establish whether these effects result from a direct interaction with Aβ or from indirect cellular or neurochemical mechanisms. Taken together, our results identify the catechol structure as a relevant molecular feature associated with reduced Aβ pathology and recovery of synaptic and cognitive function in vivo, supporting its further investigation as a scaffold for therapeutic development in Alzheimer’s disease.

## Acknowledgments statement

We are grateful to Dr. Clorinda Arias for providing additional 3xTg-AD mice that allowed us to complete the experiments, and to Dr. Yazmín Ramiro Cortés for technical assistance with confocal microscopy. We also thank Dr. Francisco Sotres-Bayón for facilitating the use of the ANY-maze software and Dr. Ruth Rincón Heredia for additional confocal support. Technical assistance from Tzindilú Molina Muñoz is greatly appreciated. We further acknowledge Marisela Hernández Aguilar, Dr. Héctor Malagón Rivero, and Z.V.D. Claudia Rivera Cerecedo for their technical contributions. This work was supported by CONAHCyT (grant CF-2023-I-189) and DGAPA-PAPIIT-UNAM (grant IN 228726) awarded to F.B.-R., and grant IF 200426 awarded to M.T.-R. E.H.-O. is a doctoral student in the Programa de Doctorado en Ciencias Bioquímicas, UNAM, and received fellowship 810635 from CONAHCyT, México.

## Author contributions

Conceptualization: F.B.-R, E.H.-O., P.M.-C., methodology and data acquisition: E.H.-O., D.K.G.-M, L.L.-N., M.T.-R., P.M.-C.; writing original-draft, E.H.-O; review and comments, E.H.-O., D.K.G.-M, L. L-N., P.M.-C., and F.B.-R.

## Conflict of interest disclosure

The authors declare no conflicts of interest.

## Supplemental figures and legends

**Supplementary Figure 1.**
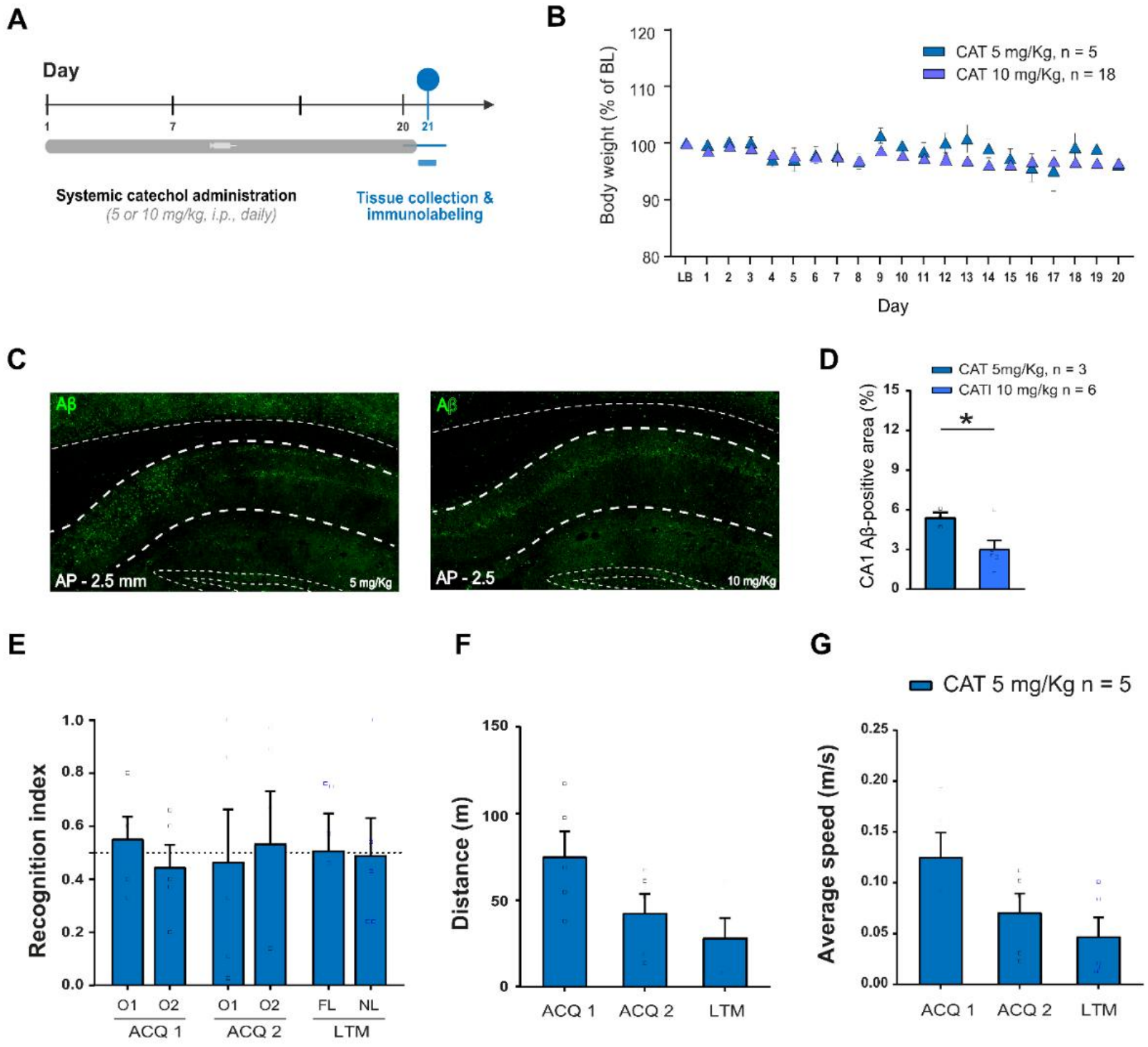
Effects of systemic catechol administration at 5 and 10 mg/kg on Aβ burden and OLM performance. **(A)** Timeline of the systemic catechol administration protocol. **(B)** Body weight normalized to baseline (BL) throughout systemic treatment with 5 or 10 mg/kg catechol. Two-way repeated-measures ANOVA showed no significant effect of treatment (F(1, 21) = 0.449, p > 0.05), a significant effect of time (F(19, 399) = 2.832, p < 0.05), and a significant treatment × time interaction (F(19, 399) = 1.875, p < 0.05). Post hoc comparisons revealed no significant differences between treatment groups at individual time points. **(C)** Representative tile-scan images of the dorsal hippocampus showing Aβ immunoreactivity (green) in 3xTg-AD mice treated with 5 or 10 mg/kg catechol. Dashed lines delineate the CA1 region used for quantification. **(D)** Quantification of the total Aβ-positive area within CA1 in mice treated with 5 or 10 mg/kg catechol. A significant difference between doses was detected (unpaired Student’s t-test, t(7) = 2.386, p < 0.05). **(E)** Recognition index across the object location memory (OLM) task in mice treated with 5 mg/kg CAT. O1 and O2 indicate object locations during acquisition (ACQ), whereas FL and NL indicate the familiar and novel locations, respectively, during the long-term memory (LTM) test. The dashed line indicates chance level (0.5). No significant differences were detected between O1 and O2 during ACQ 1 (paired Student’s t-test, t(4) = 0.633, p > 0.05) or ACQ 2 (paired Student’s t-test, t(4) = −0.174, p > 0.05), or between FL and NL during the LTM test (paired Student’s t-test, t(4) = 0.065, p > 0.05). **(F)** Total distance traveled across OLM sessions in mice treated with 5 mg/kg catechol (one-way repeated-measures ANOVA, F (2, 8) = 35.44, p < 0.001). **(G)** Average speed across OLM sessions in mice treated with 5 mg/kg catechol (one-way repeated-measures ANOVA, F (2, 8) = 34.77, p < 0.001). Data are presented as mean ± SEM. *p < 0.05.

**Supplementary Figure 2.**
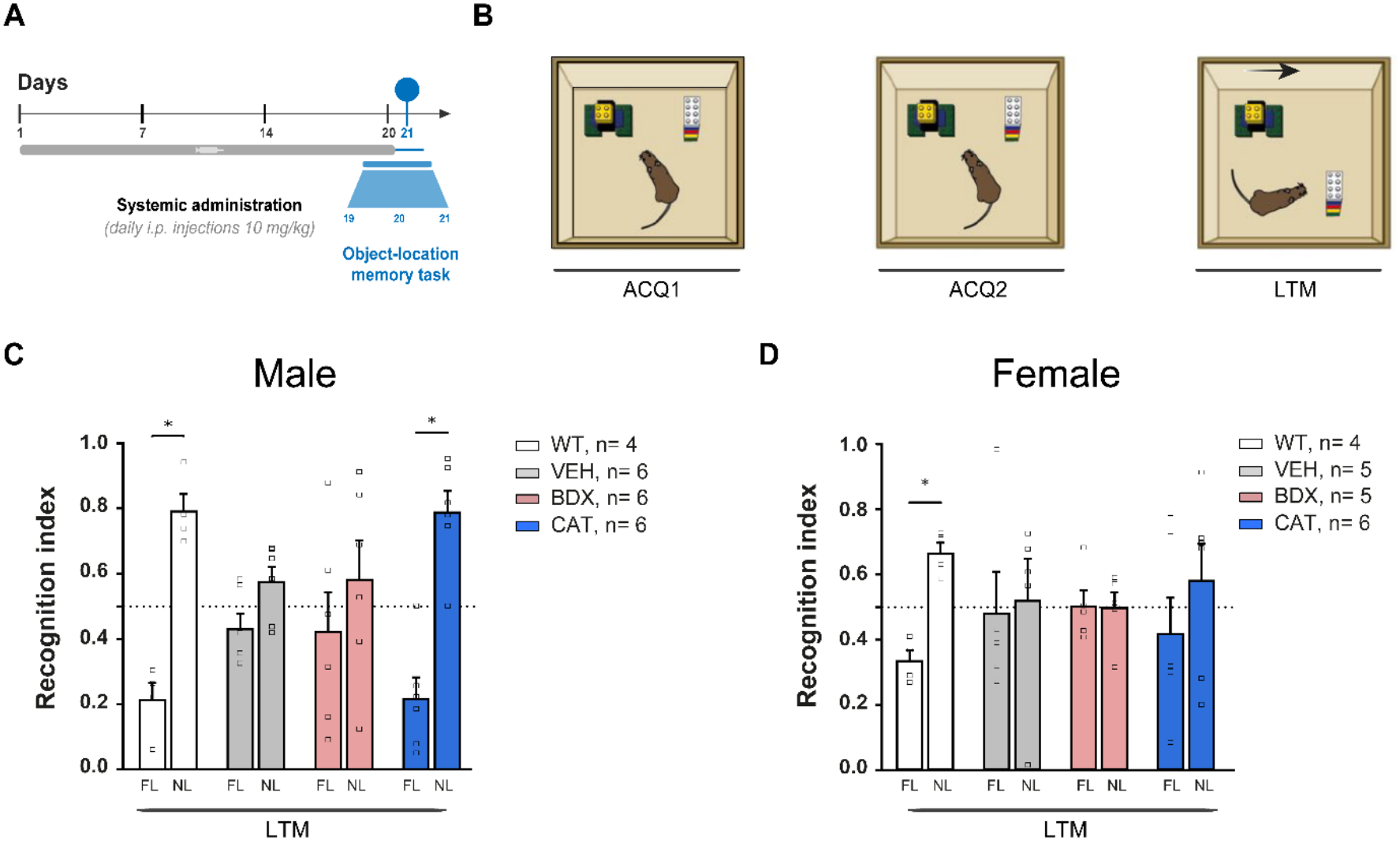
Systemic catechol administration, but not benzodioxole, restores OLM memory in male 3xTg-AD mice, whereas no memory improvement is detected in females. **(A)** Timeline of the systemic treatment protocol. **(B)** Experimental design of the object location memory (OLM) task. **(C)** Recognition index during the long-term memory (LTM) test in 12–14-month-old male WT and 3xTg-AD mice treated with vehicle, benzodioxole, or catechol. Paired Student’s t-tests comparing the familiar location (FL) and novel location (NL) showed a significant preference for the novel location in WT mice (t (3) = −5.431, p < 0.05) and catechol-treated 3xTg-AD mice (t (5) = −4.332, p < 0.01), but not in vehicle-treated (t (5) = −1.504, p > 0.05) or benzodioxole-treated (t (5) = −0.660, p > 0.05) 3xTg-AD mice. **(D)** Recognition index during the LTM test in 12–14-month-old female WT and 3xTg-AD mice treated with vehicle, benzodioxole, or catechol. Paired Student’s t-tests comparing FL and NL showed a significant preference for the novel location in WT mice (t (3) = −5.047, p < 0.05), but not in vehicle-treated (t (4) = −0.151, p > 0.05), benzodioxole-treated (t (4) = 0.048, p > 0.05), or catechol-treated (t (5) = −0.728, p > 0.05) 3xTg-AD mice. Data are presented as mean ± SEM. *p < 0.05.

**Supplementary Figure 3.**
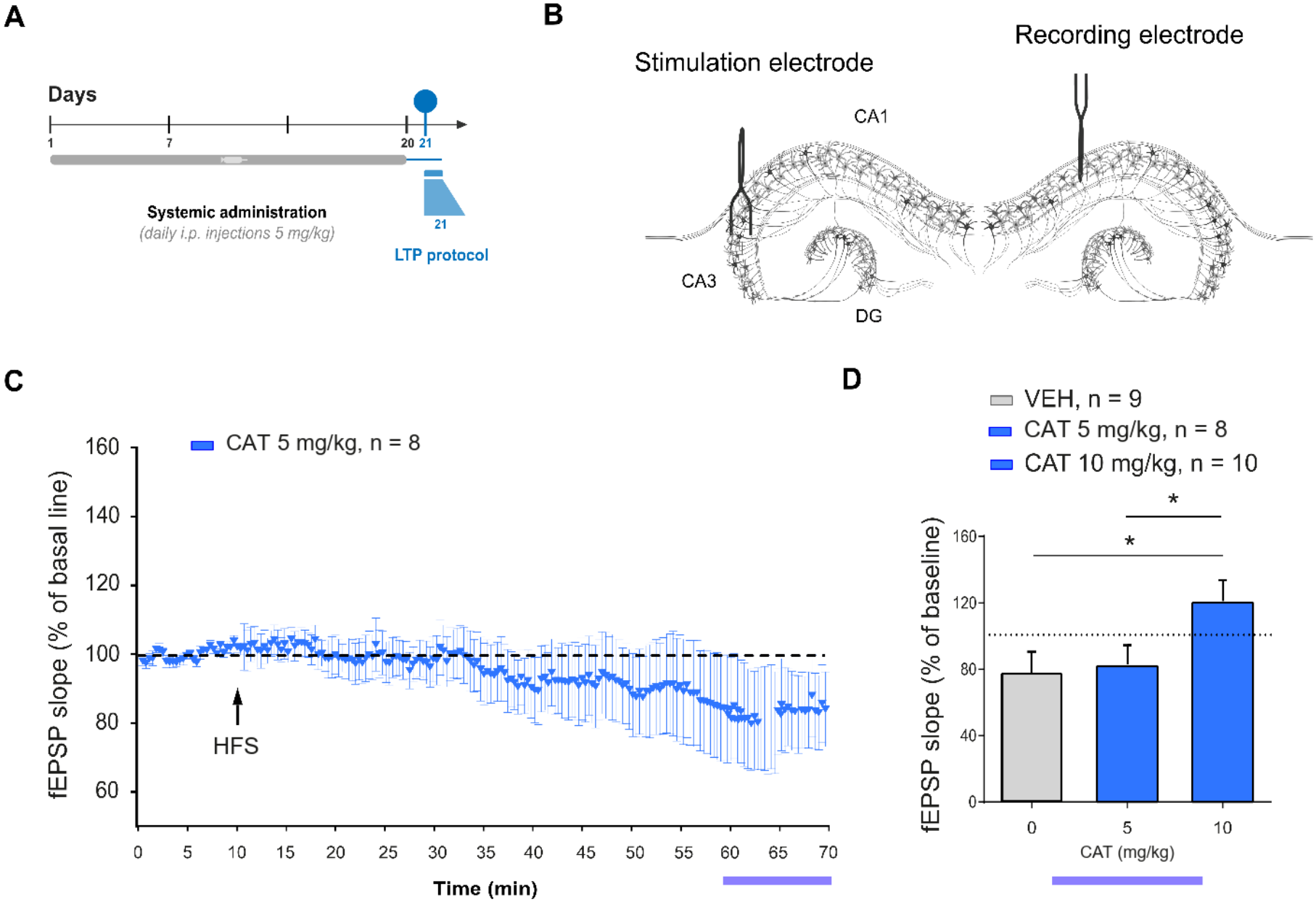
Systemic administration of 5 mg/kg catechol does not improve hippocampal synaptic plasticity in 3xTg-AD mice. **(A)** Timeline of the systemic catechol treatment protocol in 3xTg-AD mice. **(B)** Schematic representation of the in vivo electrophysiological recording configuration, with stimulation of the Schaffer collaterals and recording of field excitatory postsynaptic potentials (fEPSPs) in CA1. **(C)** Time course of the normalized fEPSP slope before and after high-frequency stimulation (HFS) in 12–14-month-old 3xTg-AD mice treated with 5 mg/kg catechol. **(D)** Comparison of the normalized fEPSP slope during the last 10 min of recording in vehicle-treated and 5 or 10 mg/kg catechol-treated 3xTg-AD mice. One-way ANOVA revealed a significant effect of treatment (F (2, 24) = 3.410, p < 0.05). Post hoc comparisons showed significant differences between 10 mg/kg catechol and vehicle (p < 0.05) and between 10 and 5 mg/kg catechol (p < 0.05), whereas no significant difference was detected between 5 mg/kg catechol and vehicle (p > 0.05). Data are presented as mean ± SEM. *p < 0.05.

**Supplementary Figure 4.**
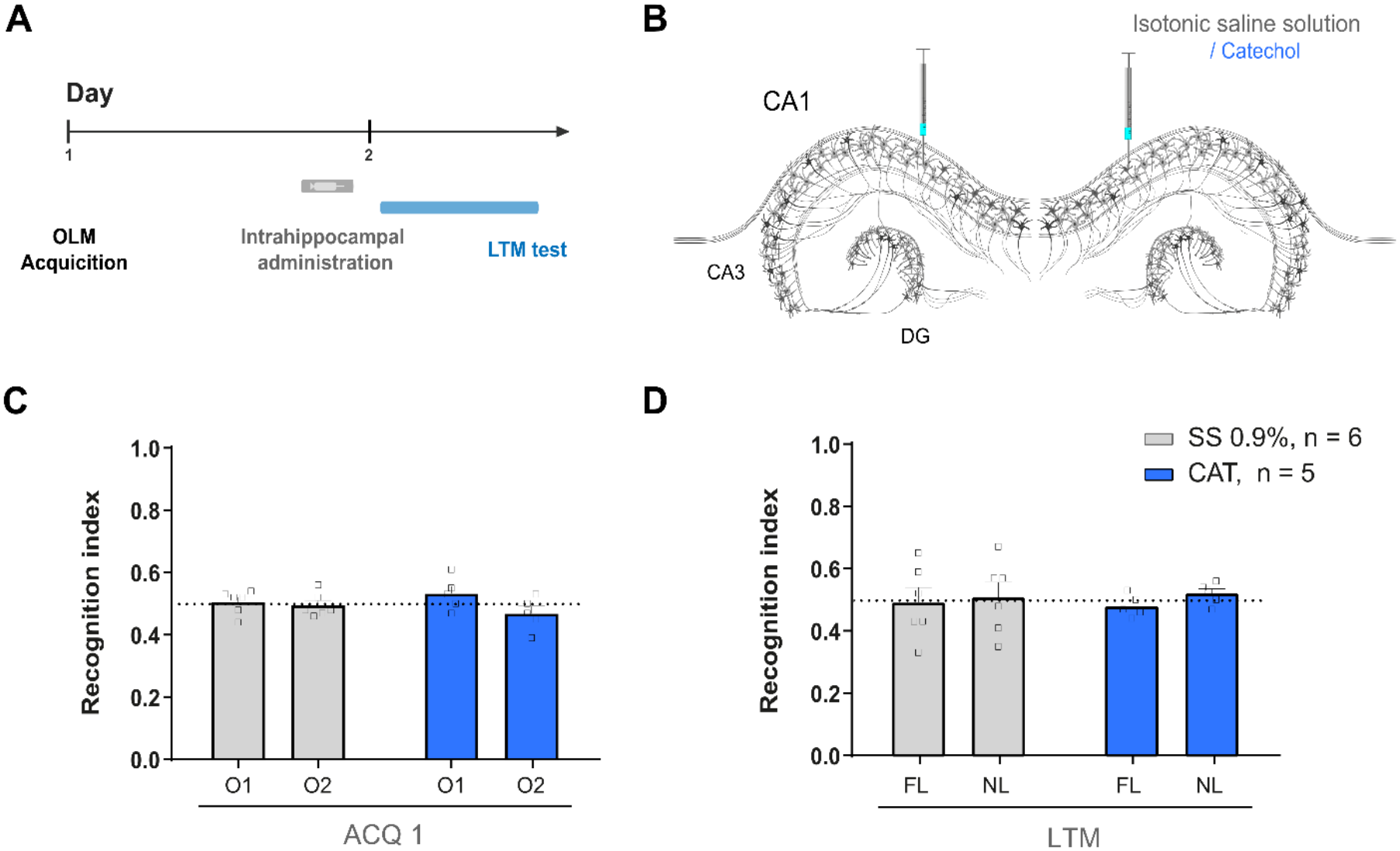
Intrahippocampal catechol administration does not improve memory in a weak OLM paradigm in young WT mice. **(A)** Timeline of the experimental protocol. **(B)** Schematic representation of bilateral intrahippocampal administration of isotonic saline solution (SS) or catechol. **(C)** Recognition index during acquisition in SS- and CAT-treated mice. No significant difference in the recognition index for O2 was detected between treatment groups (unpaired Student’s t-test, t (9) = 0.212, p > 0.05). **(D)** Recognition index during the long-term memory (LTM) test. No significant difference in the recognition index for the novel location (NL) was detected between SS- and catechol-treated mice (unpaired Student’s t-test, t (9) = −0.985, p > 0.05). O1 and O2 indicate object locations during acquisition; FL and NL indicate the familiar and novel locations, respectively, during the LTM test. Data are presented as mean ± SEM.

**Supplementary Figure 5.**
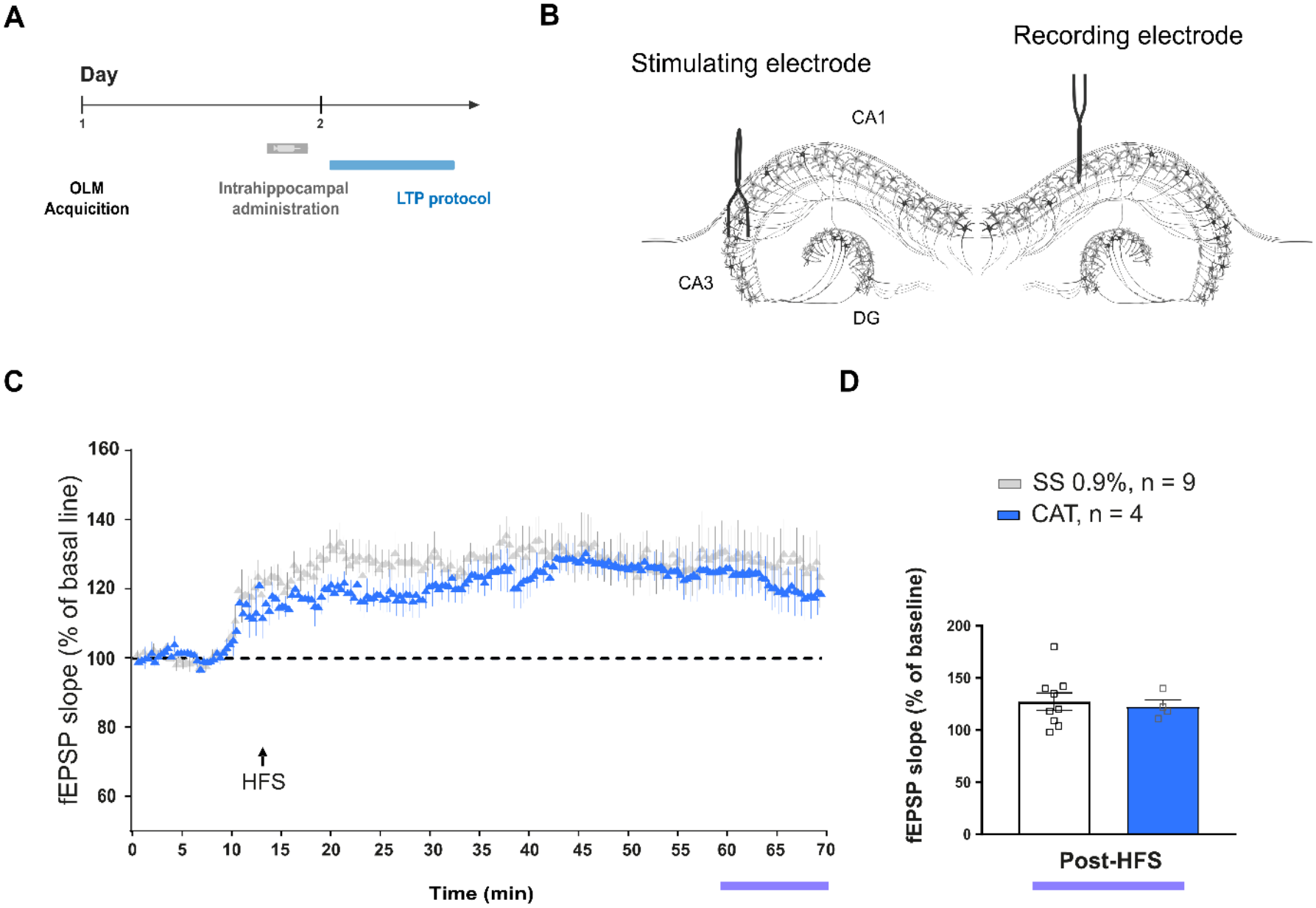
Intrahippocampal catechol administration does not impair hippocampal synaptic plasticity in young WT mice. **(A)** Timeline of the in vivo long-term potentiation (LTP) protocol in young WT mice. **(B)** Schematic representation of the in vivo electrophysiological recording configuration, with stimulation of the Schaffer collaterals and recording of field excitatory postsynaptic potentials (fEPSPs) in CA1. **(C)** Time course of the normalized fEPSP slope before and after high-frequency stimulation (HFS) in 3-month-old WT mice following intrahippocampal infusion of isotonic saline solution (SS) or catechol. **(D)** Comparison of the mean normalized fEPSP slope during the last 10 min of recording. No significant difference was detected between SS- and catechol-treated mice (unpaired Student’s t-test, t (11) = 0.340, p > 0.05). Data are presented as mean ± SEM.

## Notes

### Competing Interest Statement

The authors have declared no competing interest.

